# Sex-linked variability in mouse decision-making

**DOI:** 10.64898/2026.12.07.771920

**Authors:** Veldon-James Laurie, Noa Magen, Sooty Shaker, Cathy S. Chen, Nic Glewwe, Micaela Porod, Anika Paulson, Alexander B. Herman, Nicola Grissom, R. Becket Ebitz

## Abstract

Sex differences in decision-making could explain broader sex differences in behaviour and/or biases in mental health conditions. Most sex differences research looks for first-order differences between the average male and female mouse. However, there are many reasons to suspect that sex could also shape variability: between animals, within animals over time, or in how animals respond to a changing environment. To understand how decision-making variability differs between male and female mice, we collected and analyzed a dataset of 104 animals (52 female) who repeatedly performed the same uncertain sequential-decision-making task. We used manifold-based analyses to characterize the geometry of state, trait, and learning variability within and between the sexes. Male mice were more variable across all axes. These results suggest that decision-making is more tightly constrained and robust to perturbation in females than in males, perhaps explaining the mixed results seen in prior studies that focused only on mean differences.

## Introduction

Sex is a significant dimension of individual difference in many species. Sex-linked morphological and behavioural features likely co-evolved with sex-biased reproductive and ecological pressures. Consider, for example, that parental care is female-biased in most mammals^1^. Early reproductive specializations in the mammalian lineage could have contributed to both a female bias in parental care and the evolution of female-specific behavioural specializations that improve offspring survival, such as a preference for low-risk decisions^2–4^. There is a major caveat to this idea, however: although there is clear neurobiological evidence for sex-linked specializations in decision-making circuits (much of it in the mouse model^5–7^), behavioural evidence is mixed^4,8^. Some studies report sex differences in risk preference (in rats:^9,10^), while others find that males and females make similar choices under uncertainty (in rats:^11^; in mice:^5^). Some studies report sex differences in impulsivity (in mice:^12^; in rats:^13,14^), while others report none (in mice:^15^; in rats:^16^) or find differences only under specific task conditions^17^ (for review, see^8,18^). Some studies report that male rodents are more exploratory than females (in mice:^19,20^), while others report the opposite (in mice:^21^; in rats:^22,23^). In short, we still do not understand how decision-making strategies differ between the sexes even in the leading animal models of human brain function.

One potential explanation for discrepant results is that there are sex differences in the structure of the variability in decision-making either within or between animals. In this view, seemingly discrepant results would be an artifact of limited sample sizes and asymmetric variability between the sexes. Indeed, there is precedent for the idea that male and female mice may have different behavioural variability in computational ethology: across repeated sessions of spontaneous open-field measurements, males had more behavioural variability than females both between and within individuals^24^. However, differences in the variability of gross behaviour do not require or imply sex differences in the variability of underlying cognitive processes or decision-making preferences. Meaningful differences in these underlying processes could resonate with theories that have long posited that sex-linked biological mechanisms should lead to greater variability in one sex or the other, either within individuals (i.e., in state variability) or between individuals (i.e., in trait variability)^25,26^.

Specific sex-linked biological mechanisms would seem to make contrasting predictions about sex differences in variability at the state and trait levels^25^. For one, because males have only one X chromosome, they have less genetic redundancy compared to females^27^. The difference in sex chromosome complement should increase trait variability between male individuals in any heritable trait and may contribute to sex differences in variability in body size^26^, intelligence test scores^28^, fear and anxiety^29^, and/or pain tolerance^30^. Further, a difference in sex chromosome complement alone is enough to alter decision-making in mice^31^ and there is some evidence of greater male variability in decision-making^32,33^, though it is not clear if it is driven by the trait level. When it comes to state variability, conversely, the estrous cycle has historically been thought to increase variability in females^34^. While there is evidence that estrous cycle modulates sexual behaviour^35^, as well as sleep, anxiety, and learning^36^, empirical evidence does not generally support the idea that the unmeasured variability in the estrous cycle generically makes female behaviour more variable (in rodents:^24,37,38^; in humans:^39^). Males also experience significant hormone cycles that could increase their state variability when left unmeasured; indeed, males may even have more variability than females across repeated measures in gross behaviour^24^ and body temperature^40,41^. Thus, while there is some reason to expect that males might have greater trait variability in decision-making, it is not clear whether males or females will have greater state variability—a striking omission, given that the hypothesized variability in females has been widely invoked to justify the exclusion of females in preclinical research^34^.

Of course, sex differences in learning and memory could also contribute to sex differences in state or trait variability in cognitive tasks. We know that women tend to outperform men in tests of verbal, episodic, and object-location memory^42^ and that female and male mice also differ in the extent to which they are sensitive to prior task experience^15,43^. Female animals tend to learn faster in some tasks^19,33,44^ while lagging males in others^45^. Learning and memory circuits are sensitized by oestrogen^36,46^, a female-associated hormone which may have sex-specific cognitive effects. Together, these observations raise the possibility that the sexes may differ in multiple distinct types of state variability: (1) in random differences due to session-to-session noise or unmeasured variables (random state variability), (2) in accumulated differences due to learning or adaptation across sessions (process variability), and (3) in differences in how rapidly animals respond to changes in task contingencies (contextual variability). The only way to determine which, if any, of these types of heterogeneity contribute to sex differences in decision-making is to optimize data collection procedures to distinguish trait, state, process, and contextual variability.

Over a period of 6 years, we collected a large repeated-measures dataset of behaviour (1,391 sessions) from a large number of mice (N = 104; 52 female) performing a classic sequential decision-making task known as a k-armed bandit. Critically, the dataset included both (1) repeated measures within animals (an average of 13.4 sessions per animal across both experiments), and (2) an explicit manipulation of the environment in a subset of animals, allowing us to distinguish multiple types of sex-linked variability. We used a model-free, non-parametric approach to identify the manifold of decision-making strategies in order to compare variability both within and between individuals^32,47^. Further, we found that male mice exhibited higher variability at every level: they differed more from each other, more from themselves over time, and were more likely to adapt their behaviour when the environment changed. Female mice, by contrast, tended to contract as a group when the environment changed. Together, these results are consistent with a model in which female decision-making is more constrained across individuals, time, and environments than male decision-making, perhaps due to sex differences in ecological and/or reproductive pressures.

## Results

A total of 104 mice (52 females) performed a probabilistic restless 2-armed bandit task in a touchscreen chamber (**Figure 1a**; **see Task design in Methods**). Two identical targets were associated with reward probabilities that changed independently and unpredictably over trials (**Figure 1b**). Both sexes completed a similar number of repeated sessions (**Figure 1c**; females: mean = 12.1, range = [4, 28], males: mean = 11.3, range = [2, 28]; two-sample K-S test, *p* = 0.171, *D* = 0.212) and there were no systematic differences in the stochastic reward schedules between the sexes (equivalent p(reward), GLME: *p* = 0.776, *β* = 0.00199, *t*(1214) = 0.285, 95% CI [−0.0117, 0.0157]). We found no sex differences in mean performance over chance, either across sessions (**Figure 1d**; LME, *p* = 0.436, *β* = -0.00316, *t*(1214) = −0.780, 95% CI [−0.0111, 0.00479]) or across mice (**Figure 1d, inset**; LM, *p* = 0.386, *β* = -0.00584, *t*(101) = −0.870, 95% CI [−0.0192, 0.0075]). However, session-level performance was more variable in males than in females (two-sided permutation test, sex labels shuffled across sessions, *p* = 0.0211, females: *Var* = 0.00469, males: *Var* = 0.00591). Individual-level performance, by contrast, had similar variability between sexes (two-sided permutation test, *p* = 0.891, females: *Var* = 0.0013, males: *Var* = 0.0014), suggesting that males may have greater session-to-session variability, but not individual-to-individual variability in performance, which we will examine in detail in **Figures 2** and **3**.

**Figure 1:**
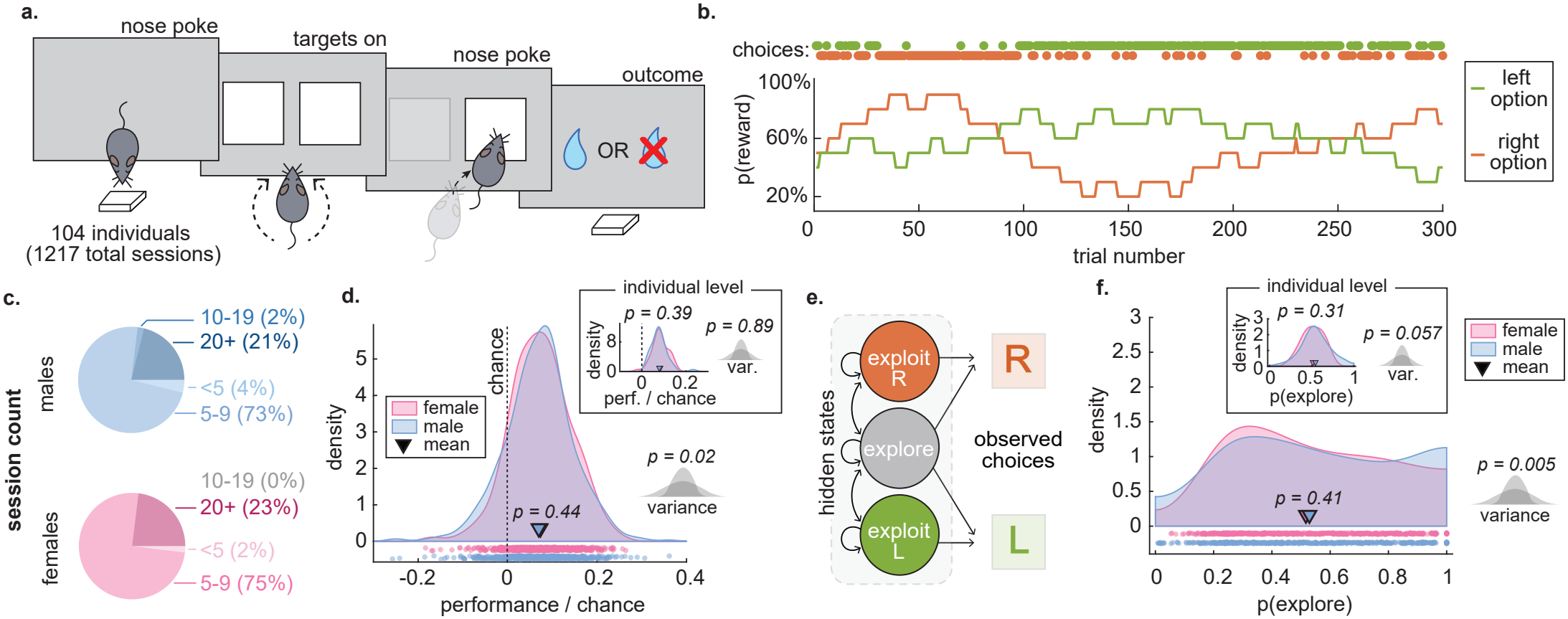
Sex differences in exploration are driven by variability, not mean performances. *a)* Trial structure of the bandit task. After initiating the trial via nose poke, mice chose between two touchscreen targets. ***b)*** Example reward schedule, illustrating the reward probabilities of 2 targets (green and yellow traces) over 300 trials. Reward probabilities walked randomly and independently. *Top)* An example choice sequence from 1 mouse. ***c)*** Distribution of counts of repeated sessions for male (blue) and female (pink) mice. ***d)*** Distribution of above-chance performance of males and females at the session level. Dots = sessions (blue = males; pink = females), dotted line = chance level, caret = mean. Inset) Same, but for the average performance of each mouse across sessions. ***e)*** A hidden Markov model (HMM) was used to infer the goal state underlying each choice. The model included one exploitative state for each target (“exploit”) and one state where any of the targets could be chosen (“explore”). ***f)*** Distribution of the probability of exploring in males and females at the session level. Same convention as *d. Inset)* Same, for average probability of exploration of each mouse.

**Figure 2:**
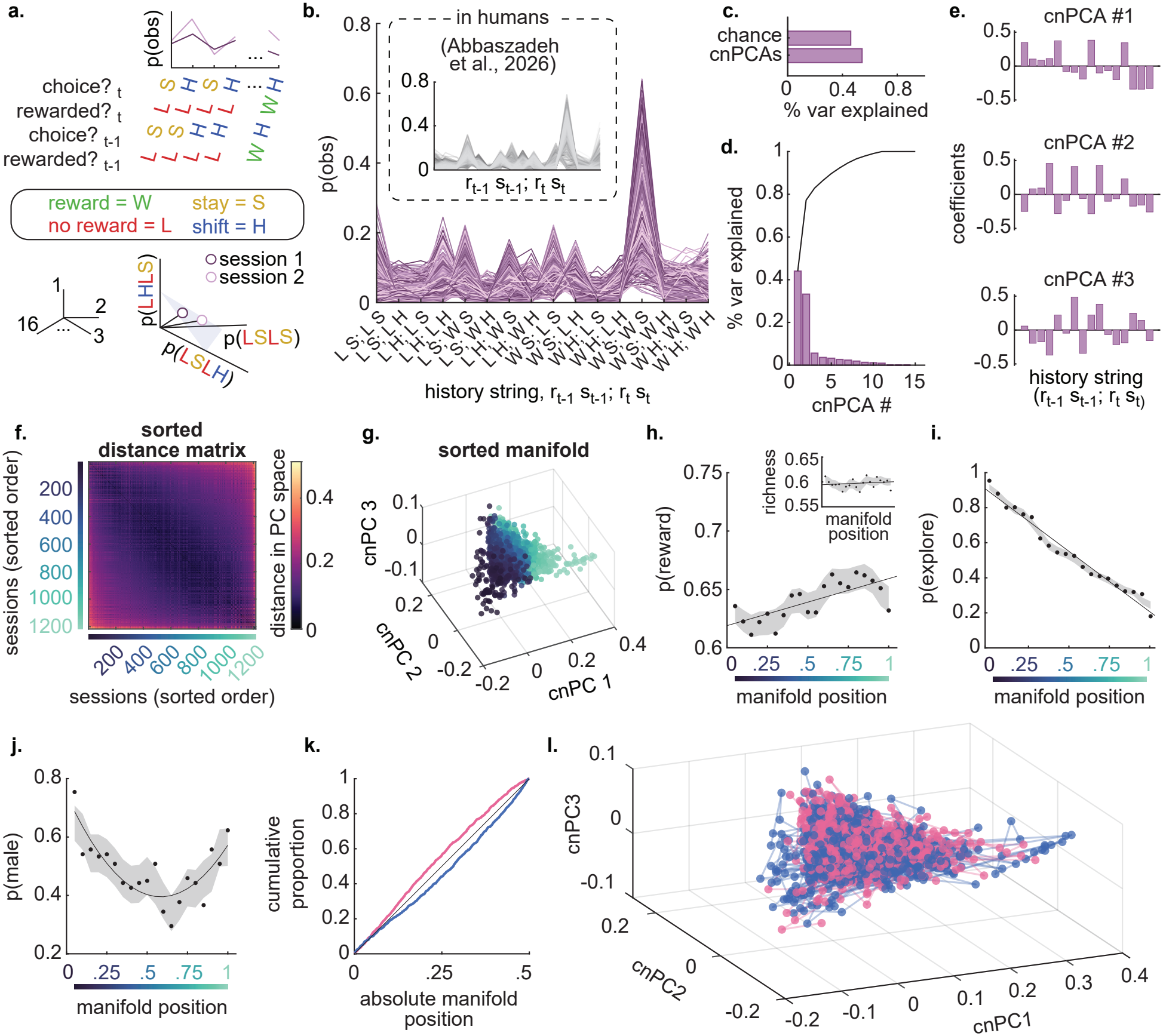
Manifold discovery method. *a)* Top) Cartoon illustrating the probability of 16 choice-reward states across trials and the projection in high-dimensional space for two hypothetical sessions. ***b)***Distribution of the 16 choice-reward states across sessions in mice. *Inset)* Distribution of the same 16 choice-reward states in humans performing a similar variation of the restless 2-armed bandit task from^32^. ***c)***Explained variance of principal components (∼54%) versus chance reward probability (∼45%), computed using confound-null principal Components Analysis (cnPCA). ***d)***Explained variance of the 15 cnPCs. The first three cnPCs explain ∼83% of the variance orthogonalized with respect to chance. ***e)***Coefficients of the 16 choice-outcome history states detailed for the first three PCs (cnPCA), same order as b. ***f)***Heatmap of pairwise Euclidean distances between sessions, measured using the top 10 cnPCs. Rows and columns are ordered by position along a one-dimensional metric multidimensional scaling (MDS) of these distances (“manifold position”). ***g)***Sessions plotted in the first three cnPCs, coloured by manifold position (dark purple to mint). ***h)***Correlation between manifold position and the probability of reward. Manifold position is quantile-binned for visualization (20 bins). Dots = means, shaded area = SEM, smoothed using a 3-point moving window. The solid black line shows the fit. *Inset)* Chance reward probability as a function of manifold position across sessions. ***i)***Probability of exploration as a function of manifold position. Same conventions as h. ***j)***Proportion of male sessions as a function of manifold position. Same conventions as h. ***k)***Cumulative distribution of females (pink) and males (blue) as a function of absolute deviation from the central manifold position. The reference line indicates the expected cumulative proportion. A trace below the reference line indicates a lower-than-expected density near the center, a trace above the line indicates higher-than-expected central density. ***l)***Visualization of males and females within the first 3 cnPCs. Sessions from the same individuals are linked together with a coloured line. Blue dots = males, pink dots = females.

### Male mice show more heterogeneity in exploration

Because different strategies can achieve similar performance in this exploratory decision-making task^19,48^, we next used latent state modeling to infer the latent states of exploration and exploitation underlying the choices (**Figure 1e**; **see Hidden Markov model in Methods**,^19,48–50^). Mean exploration levels did not differ between sexes, either across sessions (**Figure 1f**; binomial GLME, *β* in log-odds: *p* = 0.413, *β* = 0.0500, *t*(1112) = 0.819, 95% CI [−0.0697, 0.170]), or across mice (**Figure 1f, inset**; LM: *p* = 0.307, *β* = 0.0295, *t*(101) = 1.026, 95% CI [−0.0275, 0.0864]). However, exploration was more variable in males than in females at the session level (permutation test, *p* = 0.005, females: *Var* = 0.0600, males: *Var* = 0.0708). Male variance was also roughly 1.8 times that of females at the individual level, although the difference was only at trend (*p* = 0.0567, females: *Var* = 0.0153, males: *Var* = 0.0271). Thus, despite nearly identical performance between the sexes, males differed more in their tendency to explore.

There were also modest differences in reward learning between the sexes. Reward history kernel analyses (**see Reward history kernels and mutual information in Methods**) showed that both sexes integrated past outcomes similarly, although males had slightly lower weighting of outcomes over the past 3 trials (**Supplementary Figure 1a**). This could imply that males’ choices were less dependent on recent history or it could imply that they simply depended on history differently. To determine which was the case, we measured the mutual information between past outcomes and choices, which revealed no sex differences for the most recent trial, which carried by far the most information about upcoming choices in both sexes, and was only modestly lower in males at longer lags (**Supplementary Figure 1b**). This suggests that the males may have been more likely to use strategies not well-captured by the reward history kernel analysis, like alternation or win-switching. Together, these results suggest that the males’ choices were just as organized with respect to recent history as those of females, but differed in subtle ways that required a different analysis approach.

### Individual differences on a low-dimensional manifold

Next, we applied a non-parametric data analysis technique to identify the meaningful dimension(s) of individual differences in strategy used by mice in this task^32,47^. Many methods for characterizing individual differences in decision-making behaviour assume a particular relationship between current choices and prior history. However, because the males’ behaviour deviated from the assumptions of traditional models, we adopted an approach that treated each session’s unique pattern of choices and rewards as a point in a high-dimensional space, and then used dimensionality reduction methods to characterize the geometry of variability in males and females (**see Manifold discovery in Methods**). Each session was re-represented as a probability vector over every possible sequence of choices (coded as stay/shift), and outcomes (coded as rewarded/unrewarded) over the last 2 trials (**Figure 2a-b**). These 16-element probability vectors can be thought of geometrically, as points in a 16-dimensional space whose axes correspond to the probability of each unique choice-reward sequence (i.e., the probability of win-stay-lose-shifting or win-stay-win-staying). An animal’s preference for particular patterns of choice-reward sequences changes the angle of their vector in this space. Because the “chance” probability of reward fluctuated between sessions for reasons beyond the animals’ control, we additionally used confound-null Principal Components Analysis (cnPCA) to orthogonalize the space with respect to the chance probability of reward (**see Manifold discovery in Methods** ;^32^). In humans, this embedding has previously revealed individual differences related to age, gender, and self-reported symptoms of anxiety and depression^32,47^.

We found that mice, like humans^32^, mostly differed along a small number of dimensions (Fig. 2c-d). After removing variance attributable to chance (45.89% of the total variance in reward-choice sequences), the first three dimensions together explained 82.86% of the remaining variance between sessions (**Figure 2c-e**). In our previous work using this method in a large sample of humans, we found that the majority of the variance between individuals appeared along a single, nonlinear axis in this space that was strongly related to the probability of exploration and weakly predicted above-chance reward. To determine whether the variability in mice was structured in the same way, we applied the same method here, using one-dimensional metric multidimensional scaling (MDS) of pairwise distances to sort sessions along a principal nonlinear axis of variability (Fig. 2f-g; **see Manifold discovery in Methods**; hereafter “manifold position”). Manifold position visually resembled position along the first principal component but was not identical, although similar results were obtained with the latter (Supplementary Figure 2.)

### Manifold order predicts performance, exploration, and sex

The same factors that predicted manifold position in humans also predicted manifold position in the mice. As expected from our use of cnPCA, which is designed to orthogonalize the manifold of behaviour with respect to chance reward, we found that manifold order was not related to chance reward probability (Fig. 2h (inset); binomial GLME; *p* = 0.153, *β* = 0.0175, *t*(1214) = 1.431, 95% CI [−0.00648, 0.0414]). Nonetheless, manifold position still predicted both (1) the reward that each mouse earned in the task (Fig. 2h; *p <* 0.0001, *β* = 0.165, *t*(1214) = 13.209, 95% CI [0.140, 0.189]), and (2) the probability of choosing to switch away from the currently chosen option (*p <* 0.0001, *β* = −1.277, *t*(1214) = −82.346, 95% CI [−1.308, −1.247]). This suggests that the principal dimension of differences did align with task performance and choice, above and beyond what was expected by chance. In humans, we previously found that the principal nonlinear axis of individual variability in a bandit task aligned most strongly with the probability of exploration inferred by an HMM^32^. We therefore next asked whether manifold position also predicted the probability of exploration in mice. We found a strong, linear correlation between the two (Fig. 2i; *p <* 0.0001, *β* = −3.194, *t*(1112) = −117.46, 95% CI [−3.229, −3.158]). Together, these results suggest that much of the session-to-session variability in mice lies in how much they explore, similar to the differences previously reported in this task in humans.

Given that males were more variable in their exploration than females at the session level (**Figure 1f**), we next asked whether this manifested geometrically as an over-representation of male sessions at the extremes of the primary axis of the manifold. Indeed, there was a moderately U-shaped relationship between manifold position and sex (Figure 2j-k), with male mice overrepresented at the extremes of the manifold (sig. effect of difference from the middle: *p* = 0.0263, *β* = 0.0625, *t*(1214) = 2.220, 95% CI [0.00726, 0.118]). This pattern mirrored what was reported previously in humans^32^. Visually inspecting the position of male and female sessions in the first three cnPCs (Figure 2l), suggested that male sessions may generally be overrepresented at the edges, so we next characterized male and female variability in the full high dimensional space.

### Male mice showed higher variability at both the trait and state level

Greater heterogeneity in male, compared to female, sessions could be due to sex differences in trait variability (i.e. differences between animals) or state variability (i.e. differences within animals across sessions). To determine whether there were sex differences in trait variability, we measured the geometric relationship between each session and the distribution of other sessions in the manifold (**see Proportion close neighbors and proximity measures in Methods**). First, we calculated the number of close neighbors: the proportion of other sessions that fell within a specific *ϵ*-distance (defined as the closest 10th percentile of all pairwise distances; **Figure 3a**). We averaged this value across sessions within mouse to get a trait-level measure. A mouse whose sessions have a larger-than-expected number of close neighbors is likely to regularly appear in a dense part of the manifold, whereas a mouse with a smaller-than-expected number is more likely to appear in a sparsely populated region. We found that female mice had a higher-than-expected proportion of close neighbors than male mice (**Figure 3b**; weighted linear regression, weighting by session count to account for the increased precision of this measure from individuals with more data; *p <* 0.001, *β* = −0.0253, *t*(102) = −3.526, 95% CI [−0.0396, −0.0111]). Because denser areas are not necessarily more central, we also measured whether female or male mice tended to be more central via measuring the distance between sessions from each mouse and all other sessions. Inverting and normalizing this average median distance measure (**see Proportion close neighbors and proximity measures in Methods**) gave us a “proximity” metric in which 0 represents the expected proximity with lower and higher values indicating more peripheral or central mice, respectively (**Figure 3c**). Female mice had higher proximity scores than male mice, indicating that female mice were more central in their manifold position (**Figure 3d**; weighted linear regression, *p <* 0.005, *β* = −0.312, *t*(102) = −2.969, 95% CI [−0.520, −0.103]). Together, these results confirmed that female mice tended to be located in denser, more central regions of the manifold than male mice.

**Figure 3:**
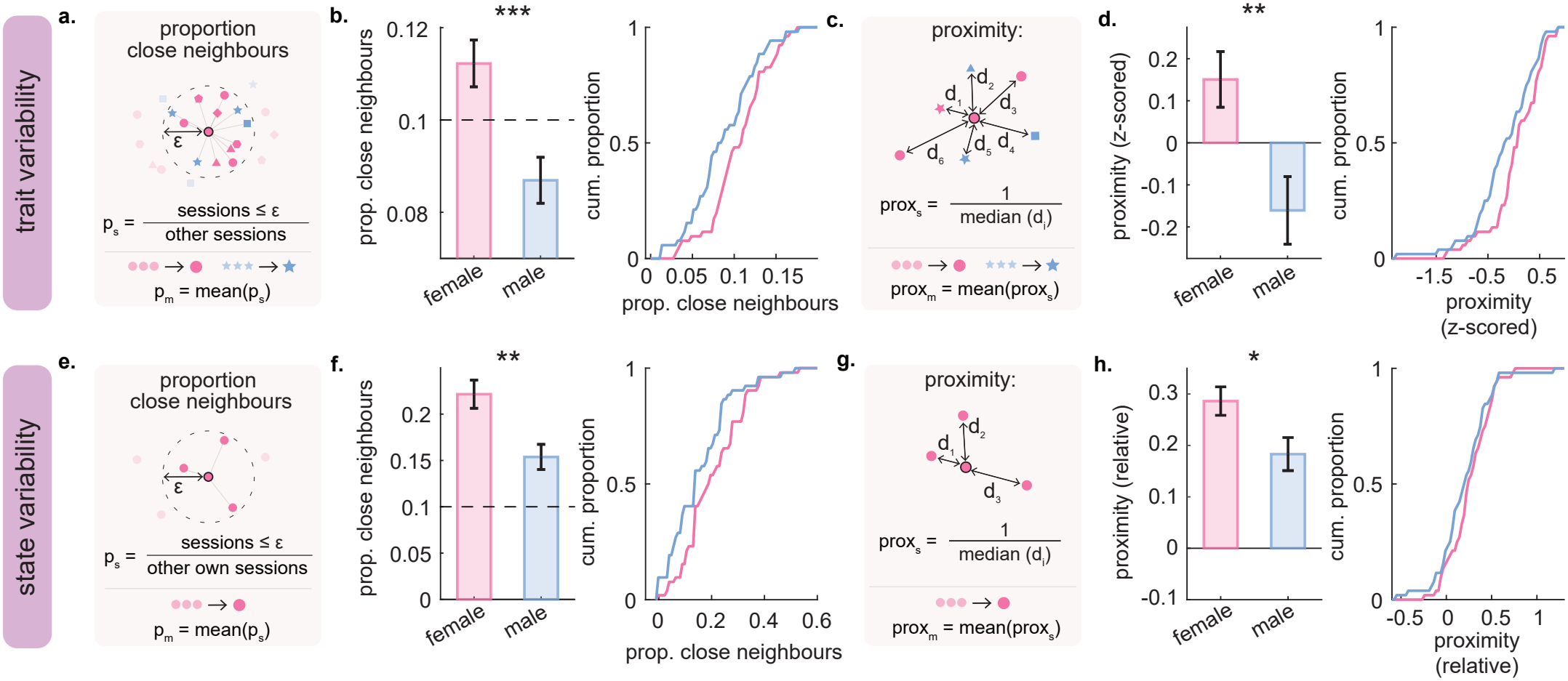
Male mice show higher variability at both the trait and state level. *a)* Cartoon illustrating the “proportion close neighbours” metric at the trait level. This metric evaluates how densely surrounded an animal’s sessions are within the manifold space. All sessions within a specified *ϵ*-distance (defined to set the expected proportion at 10%), are considered “close neighbours”. ***b)****Left)* Proportion of close neighbors averaged across sessions within each female and male mouse, and weighted to control for differences in the number of sessions. Thin horizontal line = epsilon value, error bars indicate ± SEM. *Right)* Cumulative distribution of the raw data for both sexes. ***c)***Cartoon illustrating the “proximity” metric at the trait level. For each session, the median distance to all other sessions is inverted and z-scored to give a proximity score (highest near the population centroid; 0 on average). Same conventions as *a*. ***d)****Left)* Proximity averaged across sessions within each female and male mouse (z-scored; weighted by session count). Error bars indicate ± SEM. *Right)* Cumulative distribution of raw data. ***e)***Cartoon illustrating the “proportion close neighbours” at the state level. Here, we consider only the proximity of neighboring sessions from the same animal, calculating a ratio of close neighbors divided by the total number of session pairs. ***f)****Left)* Proportion of each mouse’s own sessions that fall within the close-neighbour distance (within-animal level), averaged for female and male mice and weighted by session count. Thin horizontal line = chance (*ϵ*), error bars indicate ± SEM. *Right)* Cumulative distribution plot for both sexes (unweighted). ***g)***Cartoon illustrating the “median proximity” metric at the state level. This metric evaluates how clustered sessions from the same individual are around their own center. Same conventions as *e*. ***h)****Left)* Proximity at the within-animal level, averaged for female and mice, and weighted by session count. Thin horizontal line = epsilon value, black error bars indicates ± SEM. *Right)* Cumulative distribution plot for both sexes (unweighted).

To determine whether there were also sex differences in state variability, we calculated the same two metrics at the intra-individual level: measuring the proximity and centrality of each session relative to other sessions from the same animal (**Figure 3e,g**). While both females and males more closely resembled themselves than they did others (close neighbors > 10%, proximity > 0), female sessions had a higher number of close neighboring sessions from the same animal than males (**Figure 3f**; weighted linear regression, *p <* 0.002, *β* = −0.0677, *t*(102) =−3.285, 95% CI [−0.109, −0.0268]), indicating that repeated sessions were more tightly clustered within females. The proximity scores also suggested that females more tightly clustered around their own median manifold position than males (**Figure 3h**; weighted linear regression, *p <* 0.02, *β* = −0.103, *t*(102) = −2.412, 95% CI [−0.188, −0.0183]). In short, male mice exhibited higher variability at both the trait and state level: they differed more from other mice on average and they differed more from themselves across repeated sessions.

### Variability in male mice grew over time

A difference in state variability could be due to a variety of factors that make different predictions about how variability should evolve over sessions. If the greater state variability in males was a product of random noise, for example, we would expect it to be stable across sessions. Conversely, if it were due to differences in how well males understood the task when data collection began, we would expect variability to decrease over time. Finally, and most interestingly, if it were due to differences in how the sexes learned from or adapted to the task, we might expect variability to grow over time in male animals. To differentiate these possibilities, we calculated the average position of each individual within the manifold space and measured their distance from the sex-specific centroid (**See General analyses in Methods**). Across all sessions, males were further from their group centroid than females (**Figure 4a**; *p* = 0.0166, *β* = 0.111, *t*(1215) = 2.399, 95% CI [0.0202, 0.202]). However, this was driven by a progressive expansion, in males, from their group centroid as sessions went on (*p <* 0.001, *β* = 9.067 × 10*^−4^, t*(587) = 3.460, 95% CI [3.921 × 10*^−4^*, 0.00142]). By contrast, females only showed a trend-level expansion (*p* = 0.0854, *β* = 3.803 × 10*^−4^, t*(626) = 1.723, 95% CI [−5.327 × 10*^−5^*, 8.139 × 10*^−4^*]). This implies that the greater variability in males was due to some kind of process noise, rather than an increase in random variability or some failure to understand the task.

**Figure 4:**
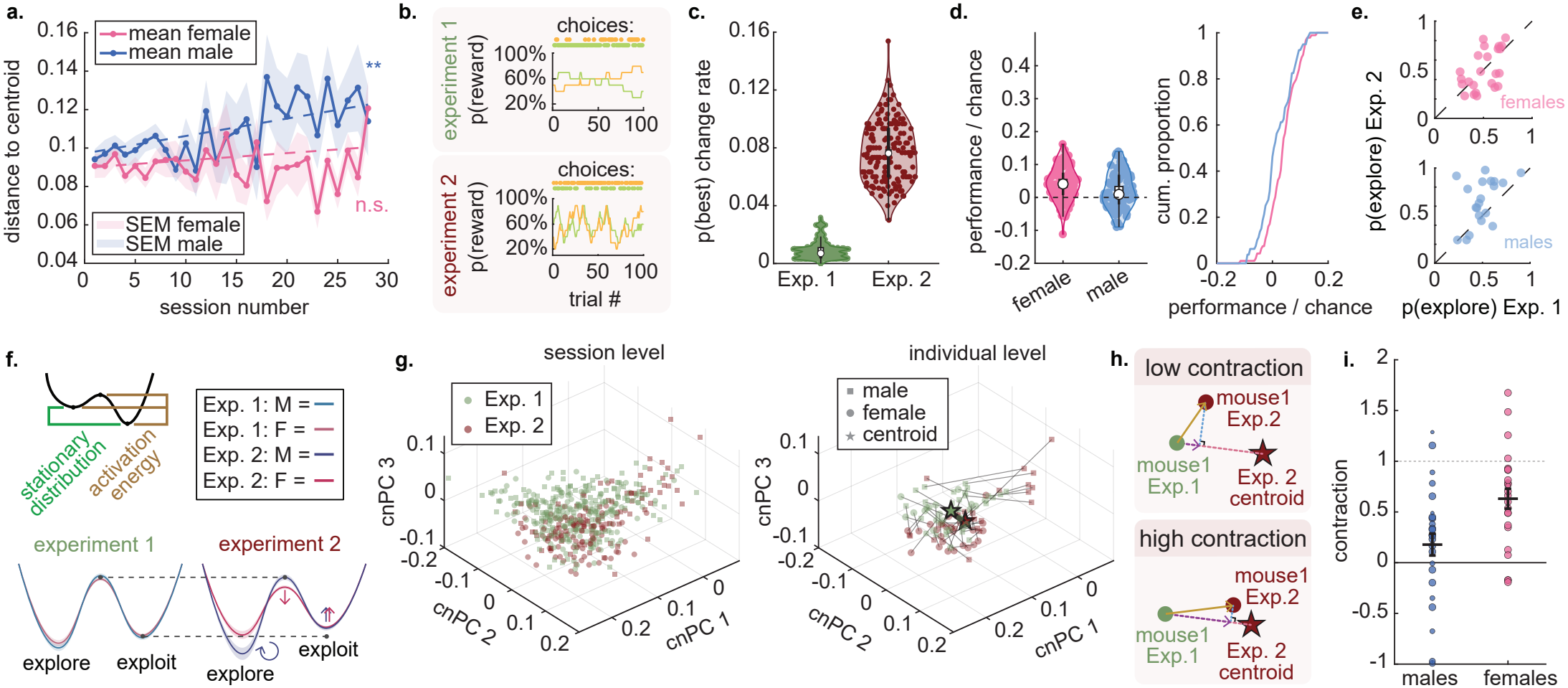
Male mice have higher process variability and adapt differently to contextual change. *a)* Mean distance from sex-specific manifold centroid across sessions in males (blue) and females (pink). Circles represent group means, shaded area represents standard error, dashed line represents linear mixed-effects fits modeling distance over sessions per sex. ***b)***Example reward schedules showing 100 trials from one session of Experiment 1 *(top)* or 2 *(bottom)*. Choices from the mice that experienced these example sessions are plotted as coloured circles along the top. ***c)***Average rate at which the best option changed for both Experiment 1, and 2. ***d)****Left)* Performance over chance plotted separately for male and female mice. Dots = sessions, dotted line = chance level, thick vertical lines = IQR, thin = whiskers, circle = median. *Right)* Cumulative distribution plots of same. ***e)***Unity plots comparing mean probability of exploration for Experiment 1 (x-axis) and 2 (y-axis) in females *(top)* and males *(bottom)*. Each circle represents an individual mouse tested in both experiments. ***f)***State dynamic landscapes are constructed via mathematical analyses of fitted HMM equations (see Methods). These landscapes illustrate how the dynamics of exploration and exploitation changed in Experiment 1 *(left)* and 2 *(right)* in both sexes ***g)****Left)* Projection of session-level mouse data onto the first 3 cnPCs, unsorted. Shown in green for Experiment 1, and brown for Experiment 2. *Right)* Projection of the mice data at the individual level, with pairs linked from one experiment to another by a grey line. ***h)***Cartoon illustrating hypothetical individual mice who do not contract towards the centroid of the new experiment *(top)* or who do *(bottom)*. ***i)***Contraction in cnPC space across males and females. Values lower than 0 indicate expansion, whereas values higher than 0 show contraction. Values equal to 1 represent a perfect contraction towards the centroid.

### Sex differences in exploration in response to environmental change

After participating in Experiment 1, a subset of the animals in this dataset also participated in a second experiment in which the volatility was increased. In order to determine whether there were sex differences in variability in response to environmental challenge, we analyzed these additional 174 sessions (females: average = 3.9, range = [2, 4], males: average = 3.3, range = [1, 4]; two-sample K-S test, *p* = 0.109, *D* = 0.333) from 48 of the 104 mice from Experiment 1 (24 females, 24 males). Experiment 2 sped up the reward probability walks such that they evolved more quickly than Experiment 1, but was otherwise identical and this change was not cued to the animals (**Figure 4b; see Task design in Methods**). This meant that the option with the highest reward probability changed more rapidly in Experiment 2 than it did for Experiment 1 (**Figure 4c**; *p <* 0.0001, *β* = 2.233, *t*(1388) = 89.139, 95% CI [2.184, 2.282]). Although this made the task more difficult, both male and female mice still performed better than chance (**Figure 4d**; females: *p <* 0.001, *t*(23) = 8.567, mean = 0.043, 95% CI [0.0324, 0.0530]; males: *p <* 0.02, *t*(23) = 2.774, mean = 0.023, 95% CI [0.00585, 0.0401]). However, in contrast to Experiment 1, females performed better than males in Experiment 2 (*p <* 0.02, *β* = −0.0212, *t*(171) = −2.519, 95% CI [−0.0379, −0.00459]). This may have been related to the fact that we saw a shift in strategy in males that was not present in females. While the females maintained roughly the same probability of exploration across both experiments (**Figure 4e**; paired Wilcoxon signed rank test; females: *p* = 0.932, *W* = 153, average difference = 0.008, difference range = [−0.320, 0.317]), males explored more frequently in Experiment 2 (**Figure 4e**; *p <* 0.007, *W* = 32, average difference = 0.155, difference range = [−0.218, 0.691]). In sum, the change to the environment brought out sex differences in performance and exploratory behaviour that had not been observed in Experiment 1.

To determine whether sex differences in exploration were linked to changes in underlying state dynamics, we analyzed the HMM using a system of equations that describes the interactions between exploration and exploitation^48,49,51^; **See Analyzing HMM dynamics in Methods**. This framework measures (i) potential energy differences between states (stability) and (ii) the activation energy required for state transitions (transition cost). We found that both males and females adopted a less stable exploitation strategy when performing in the second experiment (**Figure 4f** ; Linear mixed-effects model; main effect of experiment: *p <* 0.0002, *β* = 0.225, *t*(82) = 3.910, 95% CI [0.111, 0.340], no main effect of sex: *p* = 0.358, *β* = −0.0667, *t*(82) = −0.924, 95% CI [−0.210, 0.0770], no sex × experiment interaction: *p* = 0.645, *β* = 0.0340, *t*(82) = 0.462, 95% CI [−0.132, 0.212]). Furthermore, while males and females had similar transition costs in Experiment 1 (*p* = 0.168, *β* = 0.0998, *t*(41) = 1.403, 95% CI [−0.0439, 0.244]), transition costs were lower in females than males in Experiment 2 (*p* = 0.0022, *β* = 0.281, *t*(41) = 3.274, 95% CI [0.108, 0.455]). As a result, where females retained the flexibility to switch between exploration and exploitation in both experiments, males became “trapped” in exploration in the second experiment, resembling findings reported previously^19^.

### Sex differences in the geometry of adaptation to environmental change

In order to understand if manipulating the environment had sex-specific effects on how mice adapted their strategies globally, we considered how male and female mice adapted their behaviour on the manifold (**Figure 2**; **See Manifold discovery in Methods**), restricting our analysis to the cohort of mice who performed in both Experiment 1 and 2 (**Figure 4g -left**). In order to determine how the animals adapted to the change in the environment, we calculated, for each mouse, its centroid in both Experiment 1 and 2. Together, these defined a vector that reflected the change in strategy from Experiment 1 to Experiment 2 (**Figure 4g -right**). We then measured the extent to which these vectors contracted towards (or expanded away from) the Experiment 2 centroid for all the mice (**Figure 4h**; **See Manifold contraction in Methods**). To the extent that the mice contract towards the group average strategy, individual variability would decrease and the mice would be more homogenous as a group. We found that female mice contracted towards the new centroid, thereby reducing their inter-individual variability as they adapted to the new reward structure (weighted mean projection = 0.631, *p <* 0.0001, *t*(23) = 6.289, 95% CI [0.428, 0.838]). Male mice, in contrast, neither contracted nor expanded, maintaining their dispersion in the manifold space (weighted mean projection = 0.178; *p* = 0.119, *t*(23) = 1.622, 95% CI [−0.049, 0.405]). As a result, males contracted significantly less than females (weighted linear regression, effect of sex: *β* = −0.453, *t*(46) = −3.043, *p* = 0.004, 95%*CI*[−0.752, −0.153]). Together, these results suggest that female mice were not less responsive to the changing environment than their male counterparts, but instead responded to a changing environment by reducing, rather than increasing their variability.

## Discussion

The sex differences in decision-making reported across studies are not always consistent^8,18^, possibly because the sexes differ not in their average behaviour, but in its variability^24–26^. Consistent with this hypothesis, we found sex differences in mice in a restless two-armed bandit task were largely related to individual variability within a low-dimensional manifold of strategies. The principal axis of variability between animals was linked to the probability of exploration, as inferred from a hidden Markov model (HMM), suggesting that mice, like humans^32^, largely differ in this task according to how much they explore. Male sessions were overrepresented at the extremes of both the principal axis and in the full space of the manifold. Males differed more from other mice than females did (greater trait variability), and more from themselves across sessions (greater state variability). State variability also grew over time in males, as they drifted further away from their group centroid across repeated sessions. This implies that session-to-session variability in males is not simply due to behavioural noise, but instead to process noise that accumulates into increasingly idiosyncratic strategies in males. Variability in males was also greater across environments: when the task became more volatile, females contracted toward the new population centroid and became less variable as a group. Males, conversely, remained more dispersed. While some began exploring more, this did not help their average performance, which lagged the females. Together, these results suggest that sex differences in uncertain decision-making are best described as differences in variance—across individuals, across time, and across environments—rather than differences in averages.

The male-specific increases in variability that we observed run counter to some historical assumptions about differences in variance between the sexes. Historically, the dominant view has been that females are more variable than males because of hormonal fluctuations^34,52^. However, meta-analyses spanning thousands of behavioural, physiological, and neural measures have now found that female rodents are no more variable than males even when researchers ignore where females are in their hormonal cycle (in mice:^37^; in rats:^38^; for review, see^53^). Males were also more variable than females in domain-specific analyses of pain^30^ and of fear and anxiety^29^. However, none of these analyses examined how individual animals vary over time. Longitudinal studies that do so have also found greater male variability from day to day or session to session, in body temperature and home-cage activity^40,41^, as well as in spontaneous open-field behaviour^24^. Yet these longitudinal studies measured physiology or spontaneous behaviours without a task, and none followed the same animals across a change in environment. Our study extends this work in multiple ways. First, we isolated variability in decision-making strategy—a domain in which sex differences have been reported previously, but with mixed outcomes across studies (males explore more:^19,20^; females explore more:^21–23^). Second, having repeated measures of each animal allowed us to decompose distinct forms of trait and state variability between the sexes. Third, by changing the environment of the task, we were able to measure directly how different contexts influence variability. Ultimately, we found that males were more variable within individuals across sessions, more variable between individuals, more variable as time went on, and more variable across environmental conditions. This convergence across four distinct levels of variability—trait, state, process, and context—makes it difficult to attribute the finding to any single source of noise, and instead suggests that greater variability may be a stable feature of how male mice engage with uncertain environments.

It is worth discussing the implications of this study for scientific research. The long-standing assumption that estrous-linked variability made females unsuitable experimental subjects contributed to their exclusion from animal research for decades^30,37,52^. Yet this assumption was not tested empirically until relatively recently, and when tested, proved unfounded^30,37,38,53^. Male-biased designs nonetheless persist in several fields, with some studies still justifying single-sex designs as a way to avoid hormonal variability in females^29,54^. Even when both sexes are included, real differences can be masked by pooling the sexes without first testing for a difference^55^. Together, these practices have left female biology understudied, with consequences that extend well beyond the laboratory. In medicine, the assumption of male-as-default has shaped both which questions were asked and how findings were translated into clinical practice; women, for example, experience adverse drug reactions 1.5 to nearly 2 times as often as men, likely in part because many drugs were developed and dosed on the basis of male data^52,56^. If our objective is truly to minimize unwanted variability, it would be males, not females, who should be excluded; indeed, others have argued that females should be the default sex when only one can be studied^24,40^. Of course, minimizing variability is not (nor should it be) the objective. Standardizing study populations to suppress biological variation can only narrow the range of conditions to which our findings apply, making results less, rather than more, reproducible across laboratories, populations, and species^57,58^.

Our results also highlight a fundamental issue with how variability is often minimized in behavioural research. Focusing an analysis primarily on mean differences is a reasonable first step, but this approach cannot tell us how any one individual varies over time^59^ and group averages can hide subgroups with opposite preferences^60^. Sex differences illustrate these problems well: even statistically significant mean differences between the sexes conceal extensive overlap between their distributions^61^, opposing effects in the two sexes can cancel out in pooled means^30,52^, and similar overt behaviour can arise from different underlying mechanisms^52,53^. Designing experiments to minimize variability can only slow our progress if our goal is to characterize how and why individuals differ^24,62,63^. In our view, part of the value of unconstrained decision-making tasks like the k-armed bandit is that they maximize, rather than minimize, variability. Because this task has a fairly flat reward function^64^, many strategies will perform similarly well^19,32,48^. Because the task does little to impose a particular solution on the population, it leaves room for natural behavioural variability to persist. That variability, in turn, can predict a range of clinically-relevant individual features^51,65–67^. Of course, the analysis approach must also preserve, rather than suppress, differences between individuals. Nonparametric manifold approaches like the one used here make surprisingly few assumptions. Yet they can be used to link behavioural observations to personality traits^32,67,68^, psychiatric symptoms^47,69^, drug effects^70^, and genetic differences^71,72^ and to design computational models that have better predictive power^65^. These methodological shifts are critical not just for understanding the diversity in a population, but also for someday understanding why some individuals, and in our case one sex, might vary more than others.

## Methods

The protocols and procedures followed here have been described in detail previously^19^. However, the data reported here were collected from new, independent cohorts of animals and have not been previously published in any form.

### Animal models and details

The animals consisted of 104 BL6129SF1/J WT mice (52 females and 52 males). All mice were cared for following the guidelines of the National Institutes of Health and the University of Minnesota. They arrived at 7 weeks of age and were housed on a reversed 12-h light, 12-h dark cycle. Mice were food-restricted to 85-90% of their free-feeding baseline body weight prior to data collection.

### Materials

Testing and training were conducted using identical triangular touchscreen operant chambers (Lafayette Instrument Co., Lafayette, IN). Two of the chamber walls were made of black acrylic plastic. The third wall contained the touchscreen and was located directly opposite the magazine. The magazine dispensed a liquid reinforcer (Ensure) via a peristaltic pump, with a typical delivery volume of 7 µl, which corresponds to a pump duration of 260 ms. Operant task programming and data collection for both training and testing were carried out using ABET-II software (Lafayette Instrument Co., Lafayette, IN)

### Task design

Animals were trained to perform a spatial 2-armed restless bandit task in the touchscreen operant chamber. The task was identical to one described previously^19^, though all data analyzed here were new. On each trial, animals were presented with two identical squares on the left and right sides of the screen. A nose poke to one of the option locations on the touchscreen was required to register a response. Each location (target) was associated with some probability of reward, which changed independently over time. In Experiment 1, there was a 10.0% chance (SD = 0.1%) that the reward probability of a given arm increased or decreased. The size of each change was 10.0% (SD = 0.5%), in either direction. In Experiment 2, the reward schedule was sped up such that the reward probabilities changed more often. On each trial, there was a 61.9% chance (SD = 3.5%) that the reward probability of a given arm increased or decreased. The size of each change was 10.6% (SD = 2.6%), in either direction. Walks were generated randomly with a few criteria: (1) the overall reward probabilities of the two arms were within 2 percent of each other, preventing one arm from being much better than the other across the whole session; (2) the reward probability could not go below 20 percent or go above 90 percent; and (3), to ensure motivation, that there were never 30+ consecutive trials where the reward probabilities of both arms were lower than 20 percent. In both experiments, mice received feedback in the form of liquid reward or reward omission. In 48 animals (24 females), rewarded choices were signaled by an explicit 12 kHz pure tone lasting 500 ms, followed by a 500 ms delay before reward delivery. In the 56 other animals, the sound of the peristaltic pump served as the reward cue.

### Data Collection

Animals ran a simple deterministic schedule on Monday to re-adapt to the operant chamber after weekends off and ran the restless bandit task each day from Tuesday to Friday. Animals ran for two rounds of four consecutive days, and within each day animals completed either 300 trials or spent a maximum of two hours in the operant chamber. On average across all sessions, animals in Experiment 1 performed 282.6 trials with a standard deviation of 42.3 trials (male average: 267.7 trials ± 54.4 SD; female average: 296.5 trials ± 17.3 SD). A subset of mice (48 of 104; all mice from one cohort) then completed Experiment 2. Data collection for this experiment used the same session structure and weekly schedule as Experiment 1, starting after mice completed their final session for Experiment 1. Experiment 2 differed in how fast option values changed, accelerating the schedules used in Experiment 1. Animals in Experiment 2 performed 281 trials with a standard deviation of 46.6 trials (male average: 260.9 trials ± 61.9 SD; female average: 298.1 trials ± 11.8 SD).

### General analyses

Data was analyzed with custom MATLAB scripts, and p-values were compared against the standard *α* = 0.05 threshold in all statistical tests. Sex differences in reward history kernel weights were tested at each of the five lags using Wilcoxon rank-sum tests. Behavioural measures that are proportions of trials (e.g., p(explore), p(switch), p(reward)) were modeled with a binomial generalized linear mixed-effects model. Sex and session number were included as fixed effects, with a separate random intercept for each animal. Behavioural measures that were not proportions of trials (e.g., performance over chance) were modeled with a linear mixed-effects model with the same fixed effects and random intercepts. For individual-level analyses, measures were averaged across session means and modeled with a linear regression, with sex and the number of sessions used as fixed effects. One-sample *t*-tests were used to test animal-level performance above chance. For permutation tests, we shuffled sex labels across sessions for session-level analyses and across mice for individual-level analyses, using 10,000 permutations in each case.

### Reward history kernels and mutual information

To estimate how past outcomes influenced current choices, we fit regularized logistic regressions (fixed *λ* = 100) to each session’s data, modeling whether mice sessions chose a given option on trial *t*. The predictors included an intercept, choice history terms for the previous five trials (+1 if that option was chosen on trial *t* −*k*, − 1 otherwise), and reward history terms (+1 if the option on trial *t* −*k* option was chosen and rewarded, −1 if the alternative option was chosen and rewarded, 0 if unrewarded regardless of choice). The choice history terms ensured that reward history coefficients isolated the effect of reward from the tendency to repeat choices.

For the mutual information kernels, we measured the mutual information between the choice and outcome on each of the previous five trials and the current choice. This approach is more flexible than the standard reward history kernel because it can account for any kind of dependence between previous choices and outcomes, including those that depend exclusively on previous experience with the chosen or unchosen option. Both types of kernels were fit to individual mice and then averaged across sessions within sex for illustration.

### Hidden Markov model

To identify when mice were engaging in exploration versus exploitation, we fit hidden Markov models (HMMs). In this framework, choices (*y*) are the “emissions” from a decision-making process in a latent, hidden state (*z*). Latent states are characterized by both the probability of selecting a particular choice (*k*, out of *N_k_* possible options) and by the probability of transitioning between states. The HMMs included two distinct types of states: an explore state and multiple exploit states (1 for each option). The emission model for the explore state was the uniform distribution,

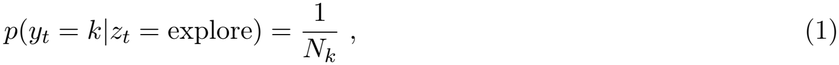

which is the maximum-entropy distribution for a categorical variable. This minimizes assumptions about explore choices without suggesting, necessitating, or imposing random decision-making during these states^50,73^. Each exploit state, on the other hand, only allowed choices to a single option,

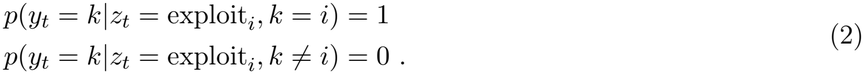

where exploit*_i_* is the exploit state corresponding to the *i*th option. The latent states are Markovian, meaning that the current state (*z_t_*) is conditionally independent of reward history, given the previous state (*z_t−1_*).

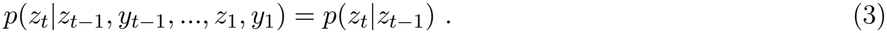

As a result, the state dynamics can be represented by a time-invariant transition matrix between states. This matrix defines a set of stochastic equations that describe the probability of transitioning between each possible combination of past and future states (i, j) at each time step. Transition matrix parameters were tied across exploit states such that each exploit state had the same probability of initiating (from exploration) and of maintaining itself. We assume that each session begins in exploration and needs to pass through exploration before transitioning between bouts of exploitation, even if only for a single trial^19,49,50,73^. We previously demonstrated that models without these design constraints tend to approximate them when fitted to sufficiently large datasets^19,50^.

Each model had 2 free parameters: the probability of persisting in exploitation and the probability of persisting in exploration. These parameters were fit via expectation-maximization with the Baum-Welch algorithm^74^, which identifies a (potentially local) maximum of the complete-data likelihood. Because mice are less persistent than other species in this task^49^, there was some tendency of individual-level models to converge to a local minimum in which exploitation reflected alternation, rather than persistence (i.e., where *p*(exploit_t_ |exploit_t*−*1_) < 0.5, an obvious outlier in the distribution of this parameter across all sessions). These solutions were rejected as invalid during the fitting procedure. The algorithm was restarted with random seeds a minimum of 20 times (up to 100 if no valid solution was found in the first 20), and the valid model that maximized the observed (incomplete) data log likelihood was selected as the best.

To infer latent states from choices, we applied the Viterbi algorithm to determine the most probable a posteriori sequence of latent states. Some sessions were excluded from analyses that depended on the HMM because a valid solution was not identified in these sessions. Sessions where the HMM could not be fit were excluded from analyses that depended on the HMM, but not from any other analyses (Experiment 1: model fit by session, **Figure 1f**, 102 / 1217 sessions excluded [8.38%], Experiment 2: model fit by session **Figure 4e**, 35 / 174 sessions excluded [20.1%]; Experiment 2: model fit by animal, **Figure 4f**, within-animal analysis 5 / 48 animals excluded [10.4%]). The HMM could fail to fit for two reasons: (1) the mouse chose a single target for the whole session (making the model parameters unidentifiable), or (2) the fitting procedure resulted in only invalid solutions.

### Manifold discovery

In order to determine how individuals differed in the task without assumptions about the computations they were performing, we re-represented each session’s behaviour as a probability distribution over strings of reward and choice history^33,47^. For each session, we calculated the probability of occurrence of specific strings of *n* prior rewards (coded as 1 for reward, 0 otherwise) and *m* switch choices (coded as 1 for switch, 0 otherwise), meaning that each session was encoded as a probability vector with length 2*^n^* ∗ 2*^m^*. Geometrically, that meant that we re-represented each session as a point on a 2*^n^*∗ 2*^m^* dimensional probability simplex (Fig. 2a-b).

To control for stochastic variability in the reward walks while visualizing and denoising the data, we used confound-null principal components analysis (cnPCA), a form of linear dimensionality reduction that removes variance attributable to known confounds via linearly orthogonalizing the principal components with respect to those confounds^32^. Standard PCA identifies a set of orthonormal “principal” axes that sequentially maximize explained variance in descending order. cnPCA performs the same procedure in the subspace of the data that is orthogonal to irrelevant confounds, which here meant the random differences in reward probability that were due to the finite sampling of the reward walks. Let **X** be the centered session-by-feature matrix of behavioural embeddings, and **C** the centered matrix of confounds (here, chance *p*(reward) in log-odds). cnPCA uses least-squares regression, **B** = **C**\**X**, to identify the feature-space directions associated with the confounds. We then identify the dimensions of greatest variance in **X** subject to being orthogonal to the rows of **B** and to all previously identified components. The resulting component scores are thus linearly uncorrelated with the measured confounds in the dataset by design.

Because there is no reason to expect the diversity of behaviour in this task to be linearly distributed within this (or any other) embedding space, we used a simple nonlinear approach to sort individuals along the primary nonlinear axis of diversity in the manifold^75^. We calculated the pairwise Euclidean distance between each individual in the cnPCA space, and then performed multidimensional scaling on the pairwise distance matrix (MATLAB: *mdscale*, criterion = metric stress). Briefly, multidimensional scaling is a dimensionality reduction algorithm that preserves Euclidean distances. It remaps a set of points into an abstract space where points that were close together in the original (unperturbed) space remain close together in the remapped space (Fig. 2f-bottom, after sorting). By sorting individuals according to their position along first output dimension of multidimensional scaling, we were able to assign positions to each individual that visually corresponded to their position along the dominant axis of variability that was apparent in the original cnPCA space. Each session’s sorted rank along the manifold was normalized to a manifold position between 0 and 1. For visualization, sessions were grouped into 20 equal-sized bins along the manifold (SEM smoothed with a 3-bin moving average), with a linear fit (or a quadratic fit for the proportion of males) plotted underneath. For the manifold plots and analyses in Figure 4 (Experiment 2), we re-fit the manifold using only sessions from mice that completed both Experiment 1 and Experiment 2, following the procedures described above. Because the components were re-estimated, positions in the two figures are not directly comparable. Scores were averaged across each mouse’s sessions within each experiment.

When calculating distances to sex-specific centroids, we computed the sex-specific centroids (the means of the animal-level positions on the top 10 cnPCAs) separately for each sex. We then also calculated the average position of each mouse’s sessions. From there, the Euclidean distance between that session’s position and the centroid of the animal’s own sex was used for the statistics. Because distances are strictly positive, we used a generalized linear mixed-effects model with a gamma distribution, with sex as a fixed effect and a random intercept for each animal. Changes in distance across sessions were tested separately for males and females using linear mixed-effects models with session number as a fixed effect and a random intercept for each animal.

### Proportion close neighbors and proximity measures

In addition to looking at position along the primary nonlinear axis of the manifold, we used distance-based methods to determine how the sessions were distributed with respect to other sessions and the whole of the manifold. Distances were computed between sessions, using each session’s coordinates in the first 10 cnPCs. Based on these distances, we calculated two complementary metrics for all sessions: the proportion of close neighbors and proximity. The proportion of close neighbors of session *i* is defined as the average proportion of sessions, P*_i_*, that fell within an *ε*-distance of a reference session’s position in cnPCA space, *x_i_*,

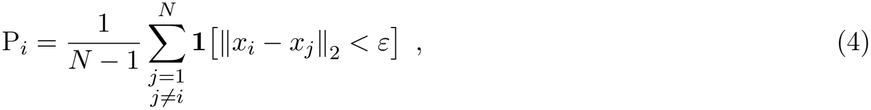

where *N* is the total number of sessions and **1**[·] is the indicator function, equal to 1 if the condition holds and 0 otherwise. *ε* was set at the 10th percentile of all pairwise between-session distances (i.e., the closest 10% of all pairwise distances). This meant that the mean proportion of close neighbors across sessions would be approximately 0.1 by construction. Sessions with values above 0.1 lie in more densely populated regions of the manifold, and those below 0.1 in sparser regions.

Because densely populated regions are not necessarily central, we also calculated the proximity of each session to all other sessions as the inverse of the median Euclidean distances,

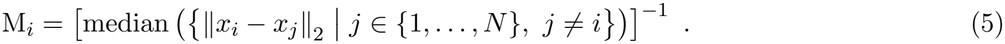

Proximity was z-scored across sessions to center and scale the measure such that 0 represented the average proximity and a unit change was mapped to the standard deviation across sessions. Both metrics were averaged within animal to give a sense of how much each animal, on average, tended to be in dense and/or central positions within the manifold (trait variability). Sex differences were assessed with a weighted linear regression, weighting each animal by its number of sessions to account for the increased precision of the session-averaged measures from animals with more data.

To measure state variability (differences within animals across sessions), we recomputed both metrics for each animal with at least two sessions, using only that animal’s own sessions to calculate the two measures. The within-animal proportion of close neighbors used the same population threshold *ε*. Within-animal median proximity was expressed relative to the population, as 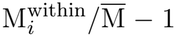, where 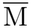 is the mean between-session median proximity; positive values therefore indicate sessions that are closer to the animal’s own sessions than sessions typically are to the rest of the population. These values were averaged within each animal and analyzed with the same weighted linear regression.

For the trait and state variability analyses, measures were averaged across sessions for each animal; for state variability, only animals with at least two sessions were included because the measures were impossible to calculate otherwise. Sex differences were tested with a weighted linear regression with sex as the predictor (weighted based on number of sessions, as animals with more sessions would have averages that are estimated more reliably). Bar plots show weighted means ± weighted standard error, alongside (unweighted) cumulative distributions for each sex. Similar results were obtained without weights.

### Analyzing HMM dynamics

In order to understand how the volatility manipulation in Experiment 2 altered exploration and exploitation, we analyzed the dynamics of the fitted HMM. This meant using statistical mechanics to estimate the potential energy landscape of states (**Figure 4f**). The energy of process state is related to the long-term probability of observing the process in those states. A low-energy state is very stable and deep and so will be over-represented in the system’s long-term behaviour. A high-energy state is less stable and so will be under-represented. The Boltzmann distribution relates the probability of observing a process in a given state *s* (*p_s_*) to the energy of that state (*E_s_*),

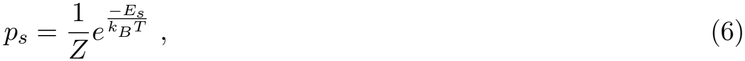

where *Z* is the partition function of the system, *k_B_* is the Boltzmann constant, and *T* is the temperature. If we consider the ratio between two states, *s* and *k*, the partition functions cancel out and the relative occupancy of the two states is

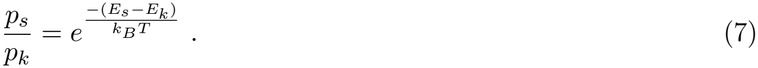

Rearranging, we can express the difference in energy between the two states as a function of the difference in the long-term probability of those states being occupied,

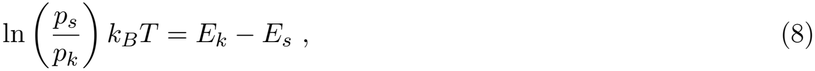

meaning that the difference in the energetic depth of the states is proportional to the log odds of each state, up to some multiplicative factor, *k_B_T*.

Because of the parameter tying in the HMM, the model effectively had two states: an explore state and a generic exploit state that described the dynamics of all exploit states. The HMM was fit separately for each mouse, with all sessions within each experiment concatenated into a single choice sequence. From there, we calculated the stationary distribution of this mouse-level transition matrix (*A_m_*). That is, we found the probability distribution *π^∗^* that satisfied

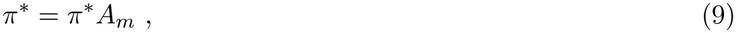

meaning the probability distribution over states that remained unchanged by repeated application of the fitted dynamics. If the transition matrix is ergodic, the stationary distribution is unique and is the (normalized) left eigenvector of the transition matrix with an eigenvalue of 1. A total of 5/48 mice (10.4%) were excluded from the within-animal analyses because the HMM failed to fit in either Experiment 1 or Experiment 2, so their explore and exploit dynamics and probabilities could not be compared across experiments. The term “stationary explore” is used to refer to the stationary probability of the explore state (the fraction of time spent exploring). In order to understand the dynamics of exploration and exploitation, we also need to estimate the energy barrier between the states. Here, we use the Arrhenius equation from chemical kinetics to relate the rate of transitions, *r*, between some pair of states to the activation energy required to effect these transitions, *E_a_*,

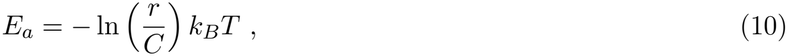

where *k_B_T* is the product of temperature and the Boltzmann constant and *C* is a constant pre-exponential factor. We take *r* directly from the entries of the HMM transition matrix. *E_a_* was calculated bidirectionally (i.e. from *r_ore→oit_* and *r_oit→ore_*). Note that these equations can only identify three discrete points on the energy landscape (an explore state, an exploit state, and the peak of the barrier between them). These three points were calculated within individuals then averaged within each sex.

For the HMM dynamics analyses, exploitation stability (the depth of the exploit state) was compared using a linear mixed-effects model with sex, experiment, and their interaction as fixed effects and a random intercept for each animal. Transition activation energies were compared between sexes separately for each experiment using linear regression with sex as the predictor, as each animal contributed a single value per experiment.

### Manifold contraction

To quantify how individual animals adapted across the manifold between Experiment 1 and Experiment 2, we restricted the analysis to animals with at least one session in both experiments (24 males, 24 females). For these animals, we found its centroid within each experiment as the average position in each of the top 10 cnPCs, and then defined its shift vector (Experiment 1 to Experiment 2) as the mean Experiment 2 centroid minus the mean Experiment 1 centroid.

To determine whether animals converged toward a common behavioural profile in Experiment 2, we computed a centroid for each sex, defined as the mean position of all mice of that sex in Experiment 2. For every animal, we took the unit vector pointing from its Experiment 1 position toward its own sex’s Experiment 2 centroid and computed the scalar projection of the shift vector onto it. This scalar indicates how far the animal moved toward the common profile for its sex. The projection was normalized by the animal’s initial distance to the centroid to ensure that a value of 1 corresponded to a shift that exactly covers the initial distance to the centroid. Positive values indicate contraction (movement toward or beyond the centroid) and negative values indicate expansion (movement away from it). Values near zero mean no net movement towards or away from the Experiment 2 centroid.

For the manifold contraction analysis, each animal was weighted by the smaller of its two session counts (Experiment 1 or Experiment 2), so that animals whose group means were estimated from more sessions had greater influence. For each sex, we then tested whether normalized projections differed from zero. This used an intercept-only weighted linear regression, in which the intercept corresponds to the weighted mean projection. Sex differences were tested with a weighted linear regression of normalized projection on sex, using the same weights.

## Acknowledgments

The authors would like to thank Lisa Curry-Pochy and Madison Merfeld for their help in data collection, Rishabh Singhal for invaluable discussion, and Bastian Bechtold for developing code for the violin plots in the results section.

## Author contributions

Conceptualization: V.-J.L., N.M., S.S., R.B.E. ; Methodology: V.-J.L., R.B.E. ; Investigation: C.S.C., M.P., A.P. ; Data curation: N.Gl. ; Visualization: V.-J.L., S.S. ; Supervision: R.B.E., N.G., A.B.H. ; Writing (original draft): V.J.L., N.M., R.B.E. ; Writing (review and editing): all authors

