## Supplemental figures 1 and 2 for "Sex-linked variability in mouse decision-making"

[1]Department of Neuroscience, Université de Montréal, Montréal, QC, Canada
[2]Department of Psychology, Swarthmore College, Swarthmore, PA, USA
[3]Department of Psychology, University of Minnesota, Minneapolis, MN, USA
[4]Department of Psychiatry, University of Minnesota, Minneapolis, MN, USA
[*]Corresponding author: veldonjames.laurie@gmail.com


### Supplemental Figures

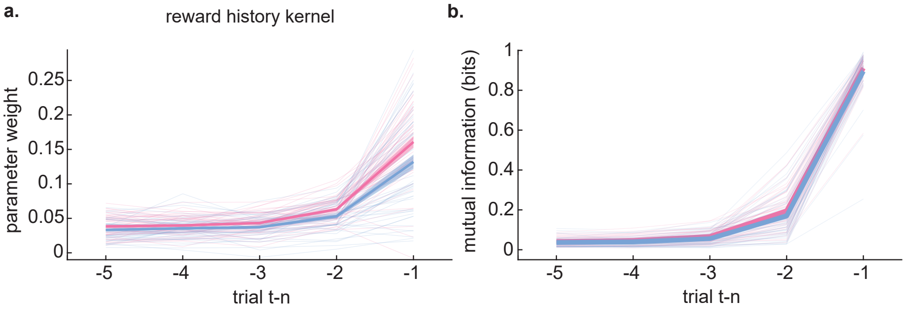


**Figure S1:** ***a)*** Reward history kernels over the preceding 5 trials in females and males. Thin lines = individual mice, thick line = sex averages. Shaded area = ± SEM. Females tended to weigh recent outcomes more strongly than males at lags 1–3 (Wilcoxon rank-sum tests, uncorrected for multiple comparisons; lag 1: $p = 0.0292$, $Z = 2.181$; lag 2: $p = 0.0154$, $Z = 2.422$; lag 3: $p = 0.0456$, $Z = 1.999$; lags 4 and 5 $p > 0.07$) ***b)*** Mutual information between choices and outcomes on each of the preceding 5 trials and the current choice, in females and males. Same conventions as *a*. Mutual information did not differ between sexes at lags 1 and 2 though was modestly higher in females at lag 3 (Wilcoxon rank-sum tests, uncorrected for multiple comparisons; lag 1: $Z = 0.13$, $p = 0.90$; lag 2: $Z = 1.77$, $p = 0.078$; lag 3: $Z = 2.03$, $p = 0.042$; lag 4: $Z = 1.89$, $p = 0.059$; lag 5: $Z = 1.66$, $p = 0.098$).

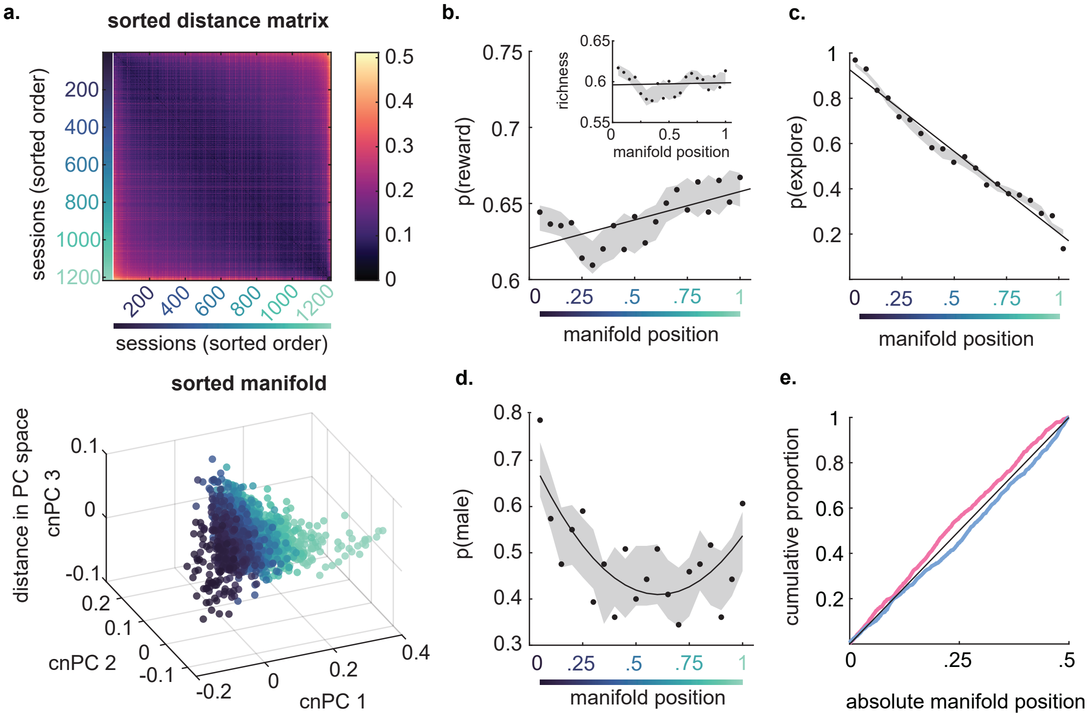


**Figure S2: Manifold discovery method.**
***a)*** *Top)* Heatmap of pairwise Euclidean distances between sessions, measured using the top 10 cnPCs. Rows and columns are ordered by session score in cnPC1. *Bottom)* Sessions plotted in the first three cnPCs, coloured by the same cnPC1 ordering (dark purple to mint), as in the colour strip beside the heatmap. Distances were computed in all 10 dimensions; only the first three are shown. ***b)*** Correlation between cnPC1 order and observed reward probability (a measure of performance). cnPC1 order is quantile-binned for visualization (20 bins). Dots = means, shaded area = SEM, smoothed using a 3-point moving window. The solid black line shows the fit (Binomial GLME; $p < 0.0001$, $\beta = 0.151$, $t(1214) = 12.119$, 95% CI $[0.126, 0.175]$) *Inset)* Correlation between cnPC1 order and chance reward probability across sessions ($p = 0.637$, $\beta = 0.00575$, $t(1214) = 0.472$, 95% CI $[-0.0181, 0.0296]$). ***c)*** Correlation between cnPC1 order and probability of exploration ($p < 0.0001$, $\beta = -3.256$, $t(1112) = -182.16$, 95% CI $[-3.291, -3.220]$). Same conventions as b. ***d)*** *Top)* Correlation between cnPC1 order and proportion of males (sig. effect of difference from the middle: $p < 0.001$, $\beta = 0.0308$, $t(1214) = 3.736$, 95% CI $[0.0146, 0.0469]$). Same conventions as b. *Bottom)* Cumulative distribution plot for both sexes.
